# A Simplified Sequencing-by-Monovalent-Binding System Enabled by Kinetically Stabilized, Non-Extendable Nucleotides

**DOI:** 10.64898/2026.12.03.770054

**Authors:** Hui Wang, Shuai Yang, JieCheng Xu, Shuguang Xuan, Di Yu, Dexia Chen, Ke Ji, Huihua Xia, Pingping Wen, Shuting Yu, Wei Chen, Gailing Li, Qingbin Chen, Changling Zhang, Luyang Zhao, Gufeng Wang, Erkai Liu

## Abstract

Sequencing-by-synthesis (SBS) is fundamentally constrained by the accumulation of residual “chemical scars” on the DNA backbone, which induce steric hindrance and progressive dephasing. Sequencing-by-binding (SBB) provides a high-fidelity alternative by decoupling base interrogation from catalytic extension, yet current implementations rely on complex multivalent architectures to overcome the transient nature of nucleotide binding. Here, we report a simplified sequencing-by-monovalent-binding (SMB) system that achieves prolonged signal persistence without the need for multivalent tethers. By synergizing a rationally engineered DNA polymerase exhibiting high intrinsic template affinity with non-extendable α,β-methylene-2’-deoxynucleoside 5’-triphosphate analogs and a non-catalytic Sr^2+^ environment, we successfully trapped the pre-catalytic ternary complex in a closed state, extending its kinetic residence time to 100-300 seconds. Implemented on a commercial high-throughput flowcell, this scarless sequencing chemistry eliminates premature covalent incorporation, substantially suppresses prephasing kinetics, and sustains signal stability. We comprehensively validated the SMB system across diverse applications. The approach demonstrated high-fidelity base calling in both 150 bp paired-end and 300 bp single-end sequencing of an *Escherichia coli* (*E. coli*) library. The PE150 run gave a mapping rate exceeding 99.99% and 98.64% of bases at ≥Q30; the SE300 run gave a mapping rate of 99.99% and 97.07% of bases at ≥Q30. For human whole-genome sequencing (WGS), SMB gave consistently—if modestly—higher single nucleotide polymorphism (SNP) and insertions and deletion (InDel) concordance than established SBS chemistry, with the largest gain in InDel calling. This streamlined SMB approach establishes a versatile, cost-effective paradigm for high-accuracy sequencing-by-binding, offering a promising alternative for both routine profiling and the resolution of complex genomic architectures.

## 1. Introduction

Next-generation sequencing (NGS) has emerged as a versatile tool across a broad spectrum of disciplines, ranging from basic biological research and clinical diagnostics to agrigenomics and personalized healthcare (1–4). After years of technical competition and market selection, sequencing-by-synthesis (SBS) employing cyclic reversible termination has established itself as the mainstream methodology for high-throughput genomic analysis (5). The platform’s dominance is primarily driven by its superior scalability and established accuracy in producing massive volumes of high-quality short reads (5–7). A general SBS workflow relies on repetitive cycles of base incorporation, signal imaging, and the subsequent chemical removal of blocking and fluorescent groups (8,9). However, this approach still faces inherent technical limitations, as practical read lengths are always restricted to several hundred base pairs and error rates rise significantly within complex genomic features, such as long homopolymer stretches (7,10).

A significant biochemical factor contributing to these limitations is the accumulation of residual linker structures, often referred to as “chemical scars” on the DNA backbone (9,11). Following the chemical cleavage of the fluorescent label in each cycle, a molecular remnant is left behind on the nucleobase (11). As these scars accumulate along the growing DNA duplex—especially within the major groove—they induce steric hindrance that interferes with the DNA polymerase (11). At the molecular level, such structural perturbations can impair the critical “fingers-closing” transition of the enzyme, which is required for correct substrate recognition and efficient catalysis (12–14). At the ensemble level, these molecular constraints lead to progressive signal decay and dephasing along with the strand advancement, leading to the reduced accuracy of the genomic data (11,15).

To address these fundamental challenges, a different paradigm known as sequencing-by-binding (SBB) has emerged, intending to achieve high-accuracy sequencing without leaving permanent covalent modifications on the nascent DNA strand (16–18). While SBS identifies bases concurrently with the irreversible covalent synthesis of the DNA strand, SBB achieves base recognition by capturing the DNA polymerase, the primer-template duplex, and the cognate fluorescent nucleotide into a stable, non-covalent ternary complex (19–21). In canonical DNA polymerase catalysis, this ternary complex exists only as a fleeting transient intermediate that rapidly proceeds to covalent nucleotidyl transfer in the presence of catalytic metal ions (e.g., Mg^2+^, Fig. 1B) (21–23). SBB methodologies, however, fundamentally reconfigure this process to halt the catalytic cycle. By utilizing non-catalytic divalent metal ions or modifying the nucleotide substrates, SBB allows stable binding of dNTPs without enzymatic extension (24,25). Consequently, SBB decouples the fluorescence base interrogation from the subsequent strand extension phase and proceeds with a scarless DNA substrate (16,18). Pioneering conceptual explorations demonstrated that base recognition could be achieved by monitoring polymerase binding kinetics, though these initial attempts suffered from low throughput, the reliance on specialized apparatus to monitor transient events, and the requirement for sequential individual nucleotide delivery (18). Recent implementations, such as the PacBio Onso system, have advanced SBB to achieve ultra-high accuracy (Q40+), particularly in difficult-to-map homopolymer regions where traditional SBS often struggles with compromised accuracy (16). However, monovalent binding systems are inherently unstable due to the high dissociation rates of single nucleotides, which typically require micromolar reagent concentrations to maintain signal persistence during imaging (17). Alternatively, the sequencing-by-avidity approach addresses kinetic instability by deploying multivalent ligands to create a kinetic trap that significantly extends signal persistence (17). While effective, multivalent avidity sequencing introduces substantial biochemical complexity, as laborious synthesis of the elaborate polymeric tethers is demanding (17).

**Figure 1.**
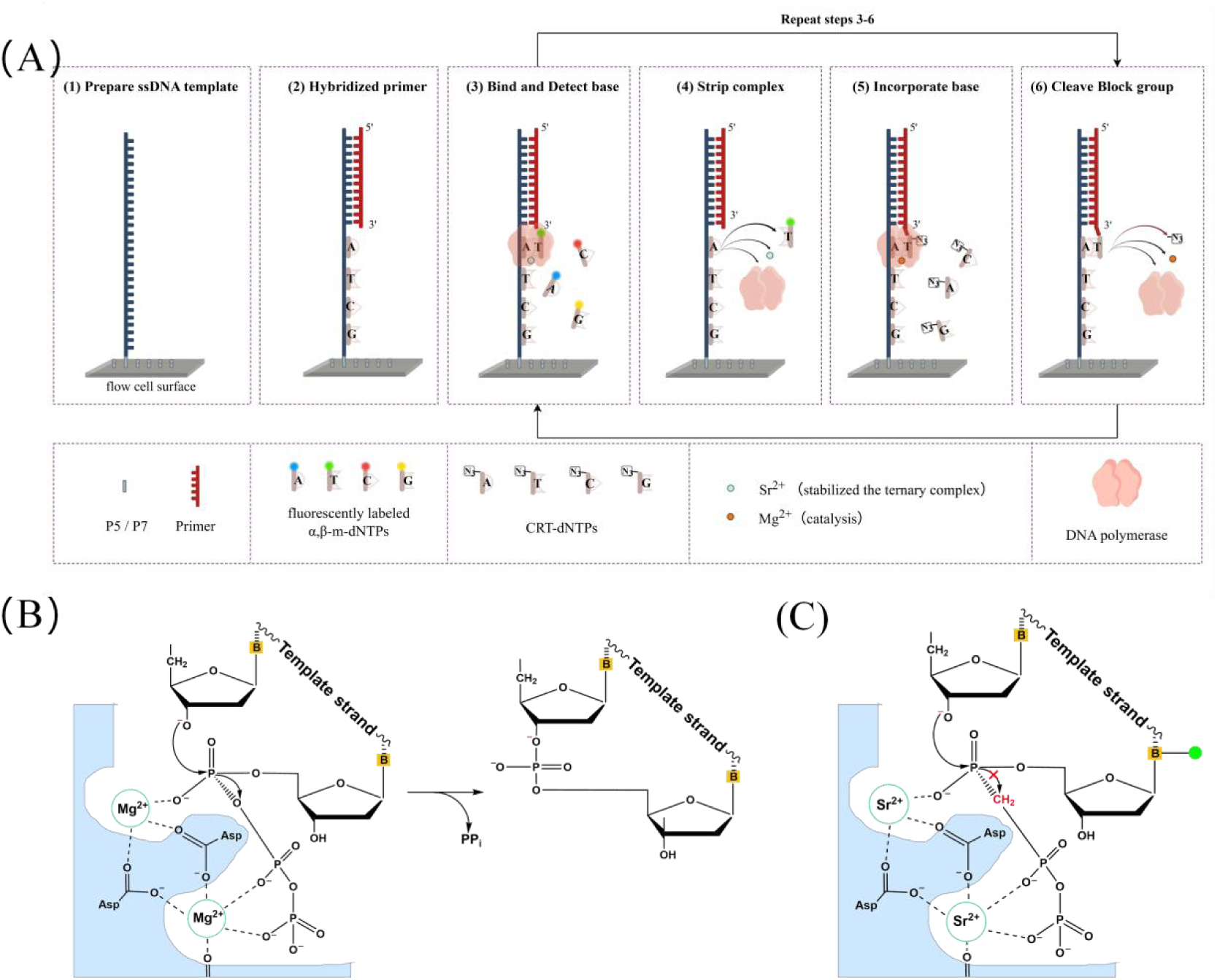
Scheme of the SMB system and its core biochemical steps. (A) Overall SMB workflow. Sequencing libraries are hybridized to surface-immobilized adapters on the flowcell, followed by bridge amplification, linearization, and sequencing primer annealing. In each detection step, fluorescently labeled α,β-m-dNTPs and the DNA polymerase are pumped into the flowcell, where they form a ternary complex with the template DNA at the interrogation position via base-pairing discrimination. After stripping the complex, the correctly paired CRT-dNTPs are incorporated at the interrogation position, followed by cleavage of the blocking group, which regenerates the 3′-hydroxyl groups for the next cycle. (B) Catalytic mechanism of DNA polymerase incorporation of the correct dNTPs form a phosphodiester bond, extending the primer by one base. (C) Monovalent binding of the fluorescently labeled α,β-m-dNTPs form a stable ternary complex with the DNA polymerase and the template DNA, enabling base discrimination.

In this work, we challenge the necessity of multivalent architectures by demonstrating that a highly stable ternary complex can be achieved within a monovalent binding framework. We show that by utilizing a DNA polymerase with high affinity for the primer-template duplex and optimizing the non-catalytic divalent metal ion environment, the residence time of the monovalent ternary complex can be prolonged to 100-300 seconds. Building upon these insights, we developed a novel sequencing-by-monovalent-binding (SMB) system driven by non-extendable monovalent nucleotide monomers. These modified monomers effectively prevent premature incorporation and mitigate prephasing errors. By implementing this simplified reaction scheme on a commercially established, high-throughput sequencing platform, we achieve high-accuracy base calling. The system’s performance was comprehensively validated across diverse and demanding applications, including standard PE150 and extended SE300 *E. coli* profiling, human whole-genome sequencing (WGS).

## 2. Materials and Methods

### 2.1 Materials

Tris, Tween-20, sodium chloride, 0.5 M EDTA (pH 8.0), and sodium L-ascorbate were purchased from Sangon Biotech Co., Ltd. (Shanghai, China). Strontium acetate, D-(+)-Trehalose dihydrate, and betaine monohydrate were purchased from Aladdin Reagent Co., Ltd. (Shanghai, China). All reagents were prepared using ultrapure water (> 18.25 MΩ cm) from a RODI water purification system (RSJ, Xiamen, China). All sequencing-related reagents and consumables, including the sequencing reagent cartridges and associated reagents (Sequence Primer 1, engineered 9°N DNA polymerase, α, β-methylene-2’-deoxynucleoside 5’-triphosphates and cyclic reversible terminator dNTPs, were obtained from Shenzhen Salus BioMed Co., Ltd. (Shenzhen, China). The concentrations of DNA were determined using a Qubit 4Fluorometer from Thermo Fisher Scientific (Wilmington, USA) with Equalbit 1× dsDNA HS Working Solution from Vazyme (Nanjing, China) for Qubit. Biolayer interferometry experiments were performed on Octet R8 platform (Sartorius, Germany). All oligonucleotide sequences (Table 1) were synthesized by General Biol Co., Ltd. (Anhui, China).

**Table 1.**
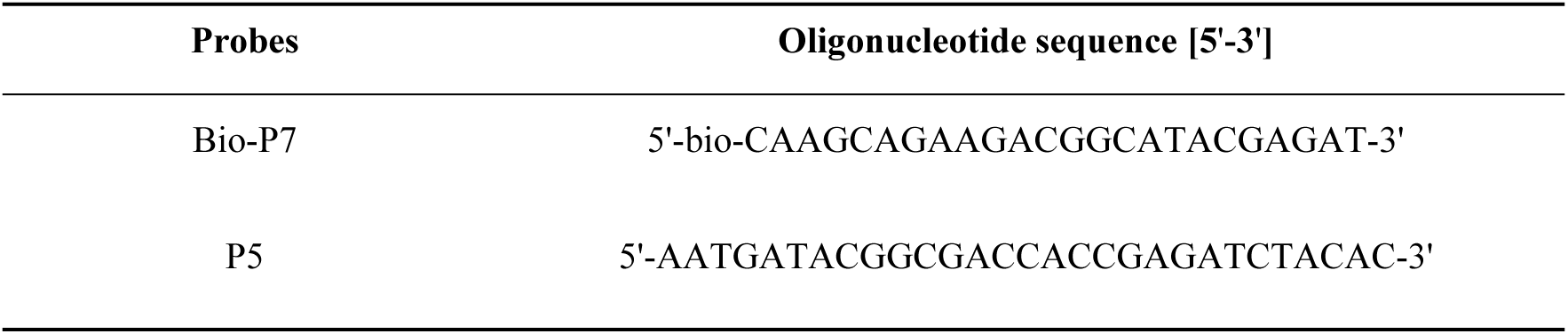
Oligonucleotide sequences.

### 2.2 Sequencing Reagents and Workflow

#### 2.2.1 Sequencing Kits and Instruments

All sequencing runs were performed on the Saluseq Nimbo RS gene sequencer (Cat# SL-Y00109; hereafter, Saluseq Nimbo) and Salus Pro gene sequencer (Cat# SL-Y00100; hereafter, Salus Pro). All sequencing reagent kits used in this study were the Saluseq Nimbo RS Sequencing Reagent Set (PRL-PE150-60M, Cat# SL-S00825; SRL-SE400-60M, Cat# SL-S01107) and the Salus Pro Sequencing Reagent Set (PRM-PE150-500M, Cat# SL-S00205). Sequencing was carried out following the Salus manufacturer’s protocols.

#### 2.2.2 Sequencing by Monovalent Binding (SMB)

All reagents used for SMB were as follows. Binding buffer consisted of 20 mM Tris, 50 mM NaCl, 0.05% Tween-20, 1.2 M betaine, 0.5 mM EDTA, 100 mM trehalose, and 15 mM SrAc (pH 8.5 at 25 °C). SMB Sequence Reagent contained 0.05 μM XFD532-α,β-m-dATP, 0.5 μM ROX-α,β-m-dTTP, 0.5 μM iF700-α,β-m-dCTP, 0.05 μM Cy5-α,β-m-dGTP, 0.025 μM CRT-dATP, 0.0125 μM CRT-dGTP, and 4% (w/v) 9°N DNA polymerase in binding buffer. In the fluorophore-swapping control experiment, the fluorescent labels on dATP and dTTP in the SMB Sequencing Reagent were exchanged (XFD532-α,β-m-dATP and ROX-α,β-m-dTTP were exchanged for ROX-α,β-m-dATP and XFD532-α,β-m-dTTP). SMB Image Reagent comprised 30 mM sodium L-ascorbate in binding buffer.

The Sequence Reagent P4 and Image Reagent in the sequencing sets were replaced with equal volumes of SMB Sequence Reagent and SMB Image Reagent while performing SMB. The SMB workflow was adapted from the Salus manufacturer’s protocols with appropriate modifications.

#### 2.2.3 Genomic Materials

The genomic samples used in this study were obtained from the following sources: (i) *E. coli* samples were obtained from the Institute of Microbiology, Guangdong Academy of Sciences (GDMCC1.176=ATCC8739), using the VAHTS Universal Plus DNA Library Prep Kit for Illumina V2 (Vazyme, Cat# ND627-02); (ii) Human genome samples were obtained from the NIGMS Human Genetic Cell Repository (HG001) by Coriell Institute, using the VAHTS Universal Plus DNA Library Prep Kit for Illumina V2 (Vazyme, Cat# ND627-02).

### 2.3 Kinetic Characterization of Ternary Complex Formation by Biolayer Interferometry (BLI)

#### 2.3.1 Preparation of Biotinylated Primer-template DNA Duplex

A total of 50 μL biotinylated DNA substrate for BLI was composed of 2.5 μL of 10 μM bio-P7 primer (5’ biotinylated), 2.5 μL of 10 μM P5 primer, 9 μL of 10 ng/μL *E. coli* library, 25 μL KAPA HiFi HotStart ReadyMix, and ultrapure water was added up to the final volume. The mixture was then amplified by a standard three-temperature PCR program: initial denaturation at 95 °C for 3 min; 4 cycles of denaturation at 98 °C for 20 s, annealing at 60 °C for 15 s, and extension at 72 °C for 30 s; final extension at 72 °C for 5 min; hold at 4 °C. Biotinylated double-stranded DNA was captured using the Dynabeads™ MyOne™ Streptavidin T1 kit (Thermo Fisher Scientific; Cat# 65604D) following the manufacturer’s protocol. The beads were washed twice with 250 μL of 0.1 M NaOH for 3 min each, and the supernatant was discarded. Then, 80 μL of formamide solution (50 mM Tris, 10 mM EDTA, 95% formamide, pH 8.2 at 25 °C) was added at 65 °C for 5 min. The supernatant was discarded, and the beads were washed with wash buffer (5 mM Tris, 0.5 mM EDTA, 1 M NaCl, pH 7.5 at 25 °C) and stored. Free biotin was subsequently removed using a QIAamp DSP DNA FFPE Tissue Kit (QIAGEN; Cat# 60404) following the manufacturer’s protocol, yielding the 5’-biotinylated primer-template DNA duplex. Finally, the primer-template DNA duplex was diluted to a final concentration of 50 nM in 1x SSC and stored at 4 °C.

#### 2.3.2 Characterization by BLI

Measurements were performed on an Octet R8 instrument using streptavidin biosensors (Sartorius; Cat# 18-5019). Prior to sample analysis, biosensors were presoaked and assembled with 50 nM primer-template DNA duplex for 300 s. Binding buffer, stripping buffer (5 M NaCl), and analytes were dispensed into black 96-well microplates (Sartorius; Cat# 18-5173) at 200 μL per well, with each buffer occupying one column and different analytes placed in separate rows of the same column. Samples were analyzed with the following method parameters. Firstly, biosensors were placed into binding buffer for 120 s to establish baseline. Next, the association reactions were carried out in different analytes which contain the corresponding dNTPs for each experiment for 150 s. The exact composition of the analytes was 25 nM 9°N DNA polymerase in the presence or absence of dNTPs (10 nM fluorescently labeled α,β-m-dNTPs or 1 μM CRT-dNTPs) depending on each experiment design. After that, biosensors were placed back into the binding buffer for 360 s to record dissociation. Finally, stripping buffer was used to remove the analyte and return the signal back to baseline. And the blank control (binding buffer) served as a reference for baseline correction. The data collected were processed and analyzed using the Octet® Analysis Studio (version 13.0.3.52).

### 2.4 On-Chip Evaluation of Ternary Complex Stability and Base Recognition Consistency by the Salus Sequencer

The *E. coli* library with a shared barcode sequence (5’-CAGTCTGG-3’) was sequenced on Saluseq Nimbo using custom sequencing program with Saluseq Nimbo RS Sequencing Reagent Set, which was supplemented with two additional reagents: SMB Sequence Reagent and SMB Image Reagent. Following the standard Saluseq Nimbo sequencing program up to the hybridization of Sequence Primer 1, the procedure was switched to custom sequencing program.

For the fluorescent retention experiment, the custom sequencing program was conducted as follows: at each base position, binding was repeated 13 times, with Wash Reagent 1 and Wash Reagent 2 washes between cycles to dissociate the ternary complex of the current cycle, and images were acquired after varying waiting periods (0 s, 50 s, 60 s, 70 s, 80 s, 90 s, 120 s, 150 s, 180 s, 210 s, 240 s, 270 s, 300 s). The cycle then proceeded to the next base position via an incorporation reaction (Sequence Reagent 2-2) and a cleavage reaction (Cleavage Reagent). Upon completion of sequencing, a report containing raw fluorescence signals was generated; the fluorescence intensity at 0 s was defined as 1 (reference), and the fluorescence intensities at subsequent time points were expressed as percentages relative to the 0 s value.

For consistency experiment, the custom sequencing program was conducted as follows: at each base position, binding was repeated 4 times, with images acquired in each and washing steps using Wash Reagent 1 and Wash Reagent 2 between cycles to dissociate the ternary complex of the current cycle. The cycle then proceeded to the next base position via an incorporation reaction (Sequence Reagent P4 and Sequence Reagent 2-2), during which an image was acquired, follow by a cleavage reaction (Cleavage Reagent). The final intensities were derived through algorithmic processing.

### 2.5 Base Calling

According to the characteristics of base sequencing, this algorithm adopts a multilayer neural network base classification model. For feature construction, for each base to be classified, the corrected intensity values from four fluorescence channels across three consecutive sequencing cycles are used as input features. The model employs a multilayer neural network as the base-calling classifier. During training, standard base labels are used as supervisory signals, and a cross-entropy loss function is optimized for classification, with strategies such as Dropout incorporated to improve generalization ability and model stability.

### 2.6 Whole-genome sequencing analysis

A single HG001 (NA12878) library preparation was sequenced on the Salus PRO platform using both SMB and SBS chemistries and on an Illumina NovaSeq platform using SBS chemistry; all three datasets were processed with one bioinformatic workflow. Reads were trimmed and filtered with fastp under identical parameters, and the fractions of bases at ≥Q30 and ≥Q40 were calculated from the filtered reads; Q40 was assessed for SMB only, because the SBS pipeline reports binned quality scores that do not resolve this threshold. Filtered reads were aligned to the reference genome with BWA-MEM, and duplicates were marked. Mapping rate and the fraction of the genome covered at ≥20× were calculated from the full (non-subsampled) datasets. To control for differences in sequencing depth, the duplicate-marked BAM files were subsampled to a uniform mean coverage of 35×, and variant calling was performed on the subsampled BAMs with DeepVariant. The resulting variant calls were benchmarked against the Genome in a Bottle (GIAB) HG001 high-confidence truth set (v4.2.1) within the corresponding high-confidence regions, using the VCF Comparator framework to derive recall, precision and F-score for SNPs and InDels.

2.7 *E. coli* genome sequencing analysis

Raw reads from three datasets—SMB and SBS chemistries in 150 bp paired-end (PE150) mode and SMB chemistry in 300 bp single-end (SE300) mode—were trimmed and filtered with fastp under identical parameters. The filtered reads were aligned to the *Escherichia coli* ATCC 8739 reference genome with BWA-MEM, and the alignments were sorted and indexed as BAM files. Duplicate reads were removed with sambamba markdup --remove-duplicates. Mapping rate, GC content, and mismatch rate were calculated from the deduplicated BAM files. For the chemistry comparison, the two PE150 datasets were subsampled to the same number of read pairs; the SE300 dataset was analysed without subsampling, using all reads retained in its deduplicated, alignment-filtered BAM file.

## 3. Results and Discussion

### 3.1 Design and Workflow of the Monovalent Sequence System

To translate the SMB concept into a practical high-throughput platform, we adapted the standard SBS workflow into a cyclical process that fundamentally separates base interrogation from catalytic extension. The biochemical reactions take place on a commercial high-density flowcell (Saluseq Nimbo series). Prior to sequencing, identical to standard SBS protocols (26), the target DNA libraries are amplified via bridge amplification, followed by linearization and denaturation to generate immobilized single-stranded templates (Fig. 1 A step 1). Our system utilizes regular sequencing primers with a free, exposed 3′-hydroxyl (3′-OH) group (Fig. 1 A step 2). Unlike alternative SBB approaches that employ 3′-terminally blocked primers (e.g., PacBio Onso′s 3′-O-azidomethyl block) to prevent premature extension, our SMB system maintains an exposed 3′-OH to minimize steric hindrance. This structural accessibility promotes rapid and thermodynamically favorable binding of the DNA polymerase and incoming dNTPs, which is consistent with the earlier pioneering studies (17,18).

Next, the cyclical SMB sequencing workflow begins with the base interrogation step (Fig. 1A, step 3). The core biochemical innovation of our strategy lies in establishing a robust kinetic trap at this very phase. To achieve this stable, non-catalytic state, we utilize a rationally designed detection mixture that simultaneously delivers a specifically engineered DNA polymerase, a specific divalent metal ion cofactor (e.g., Sr²⁺), and four α,β-methylene-2′-deoxynucleoside 5′-triphosphates (α,β-m-dNTPs), each labeled with a spectrally distinct fluorophore. Synthesis of the α,β-m-dNTPs is described in the Supplementary Information. The synergistic action of these three components is essential for realizing the non-covalent trapping mechanism. First, the DNA polymerase was rationally engineered for its high intrinsic affinity for the primer-template duplex, which forms the biophysical foundation for stabilizing the ternary complex. Second, modified nucleotide structures, featuring a methylene group replacing the canonical bridging oxygen between the α- and β-phosphates (Fig. 1C), were adopted to completely prevent base incorporation at the exposed 3′-OH. This structural modification yields a non-cleavable substrate that halts nucleotidyl transfer by blocking cleavage of the α-β phosphoanhydride bond, a prerequisite for subsequent pyrophosphate departure and phosphodiester bond formation (25). Furthermore, by introducing all four dNTP species concurrently, we streamline the workflow compared to early SBB implementations that required sequential, single-base delivery (18). Finally, the inclusion of Sr^2+^ in an optimized buffer further enhances the interaction between α,β-m-dNTPs and DNA polymerase (27). Consequently, guided by Watson–Crick base-pairing, the DNA polymerase, primer-template duplex, and cognate α,β-m-dNTPs rapidly assemble into a stabilized ternary complex (Fig. 1C). Because the methylene modification lacks the requisite structure for nucleotidyl transfer and the optimized metal ion environment highly stabilizes the binding, the complex is securely trapped in a closed, non-reactive state. Non-cognate nucleotides fail to achieve this stable conformation and are efficiently removed during a subsequent wash step. This leaves only the specifically bound, correct fluorescent substrate at each cluster for static optical signal acquisition.

Following imaging, a stripping buffer is applied to rapidly dissociate the ternary complex, washing away the polymerase and labeled nucleotides to regenerate the naked primer-template duplex (Fig. 1A, step 4). To advance the sequence, a separate incorporation mixture containing DNA polymerase, non-fluorescent 3′-azidomethyl-blocked dNTPs (hereafter referred to as cyclic reversible terminator dNTPs, in short as CRT-dNTPs), and catalytic metal ions (e.g., Mg²⁺) is delivered. The polymerase then catalyzes a single-base, template-directed extension (Fig. 1A, step 5). Finally, the cleavable azide moiety at the 3′ terminus is removed via Staudinger reduction, exposing a free 3′-hydroxyl group for the subsequent sequencing cycle (Fig. 1A, step 6).

By decoupling the interrogation and extension phases, this workflow effectively addresses the root causes of conventional SBS limitations. On one hand, because the α-β-methylene modification renders the interrogating nucleotides strictly non-extendable, premature strand extension is chemically impossible, thereby drastically reducing prephasing accumulation during sequencing. On the other hand, because the subsequent incorporation step relies solely on CRT-dNTPs, without base modifications, the growing DNA strand is completely devoid of the bulky residual from fluorophore linkers—or chemical scars—that plague traditional SBS. This scarless extension chemistry ensures that the DNA polymerase maintains native-like efficiency in subsequent cycles, paving the way for sustained signal intensity and high-accuracy sequencing. Moreover, the SMB chemistry involves fewer synthesis steps compared to standard SBS workflow, reducing both the structural complexity of the organic reagents and reagent consumption.

### 3.2 Kinetic Characterization of Ternary Complex Formation

To investigate whether the designed monovalent framework could stabilize the transient ternary complex, we evaluated its binding kinetics using Bio-Layer Interferometry (BLI). While BLI is predominantly utilized to investigate protein–protein interactions (28), its real-time, label-free, and solid-phase configuration makes it a suitable analytical platform to monitor the molecular assembly dynamics on a DNA-functionalized interface (29,30), closely mimicking the interfacial environment of a sequencing flowcell.

DNA template was immobilized onto the biosensor surface and equilibrated in a binding buffer to establish a stable baseline. Next, we monitored the association phase of the molecular complex over a 150-second temporal window (Fig. 2). The engineered polymerase concentration was controlled at 25 nM to minimize non-specific aggregation. At this concentration, the binary interaction between the polymerase and the surface-immobilized DNA exhibited a steady, progressive binding profile, reaching an interference shift of >0.3 nm after 150 seconds. The optical response of this binary interaction serves as a critical reference for evaluating subsequent ternary complex formation. Our experiments monitored the initial association phase prior to reaching thermodynamic equilibrium. Under these conditions, the initial slopes of the association curves directly reflect the binding kinetics.

**Figure 2.**
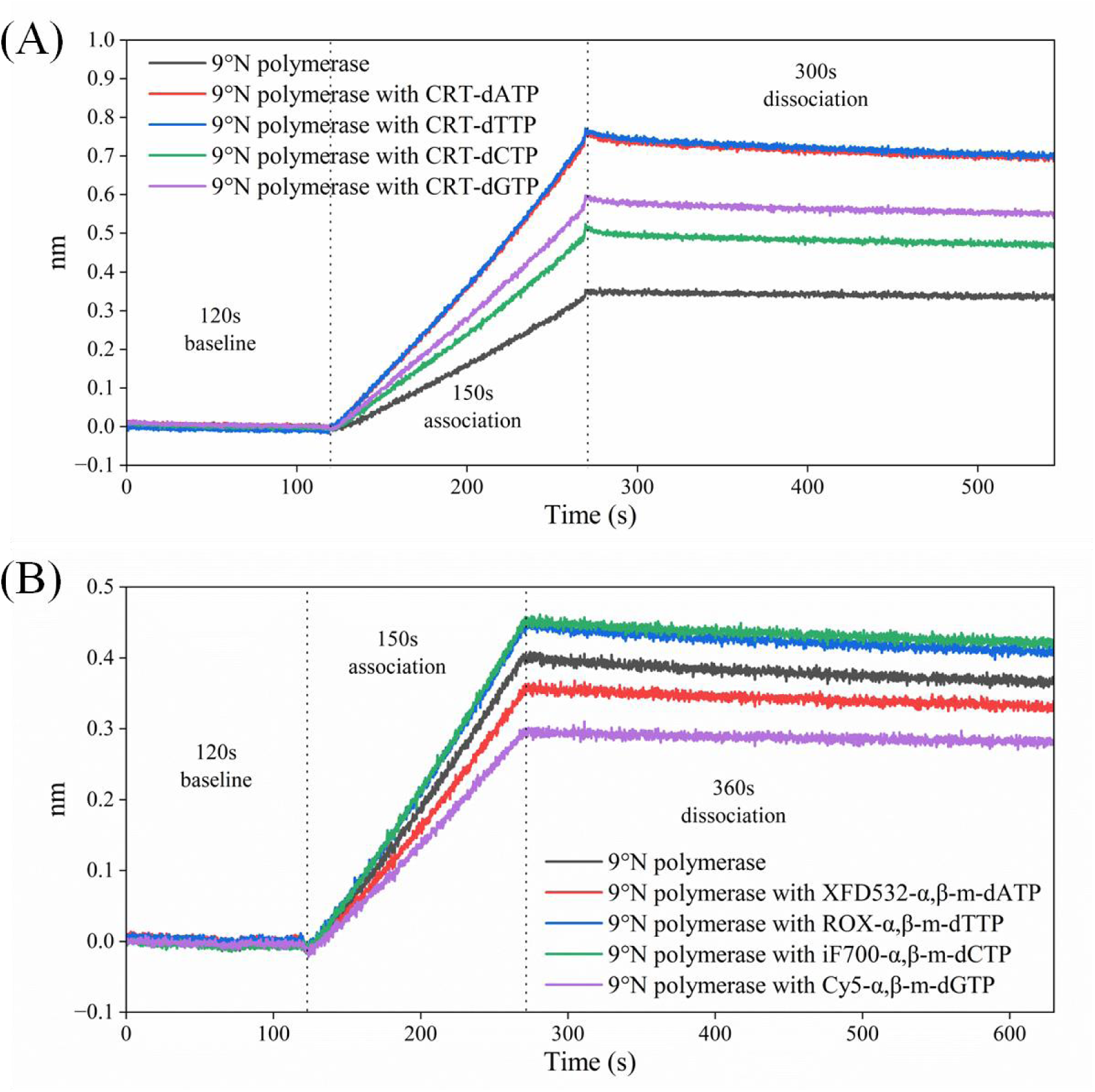
Biolayer interferometry analysis of the interaction between 9°N DNA polymerase and primer–template DNA in the absence and presence of dNTPs. Sensorgrams were recorded to characterize the association and dissociation of 9°N DNA polymerase with primer-template DNA duplex, in the absence and presence of (A) 1 μM CRT-dNTPs and (B) 10 nM fluorescently labeled α,β-m-dNTPs.

To interrogate ternary complex assembly, we first introduced CRT-dNTPs with 3’-azidomethyl-blockage and natural base structures. For all four CRT-dNTP species, the initial association slopes were distinctly steeper than that of the polymerase-only control (Fig. 2A). This accelerated optical response suggests that the CRT-dNTPs actively facilitate the rapid assembly and conformational closure of the ternary complex. In contrast, we observed divergent kinetic behaviors when interrogating the system with fluorescent α,β-m-dNTPs. Two of the dNTP species (T and C) exhibited steeper association slopes, similar to their non-fluorescent counterparts. However, the other two groups (A and G) displayed shallower slopes than the binary control (Fig. 2A and 2B). This indicates that the bulky fluorophores or their linker structures can exert steric hindrance during the initial binding process. Consequently, they negatively impact the initial assembly rate of the ternary complex for specific bases.

Despite these distinct differences in association kinetics, the subsequent dissociation phase revealed a unifying structural stability. Conventional wild-type DNA polymerases typically exhibit rapid binary dissociation, with rate constants (K_off_) ranging from 0.1 s^-1^ to 1 s^-1^(31,32). In contrast, our monovalent system demonstrated a notably slow dissociation profile ( K_off_ ≈ 0.002 s^-1^) (Table S1). Crucially, the dissociation trajectories for both the binary and all ternary complexes remained parallel. They maintained a stable dissociation trend for over 300 seconds in a wash buffer free of enzyme and dNTPs. This prolonged stability represents a significant kinetic advantage over early SBB demonstrations, where the transient nature of the DNA polymerase yielded a narrow observation window of less than 20 seconds and 60 seconds (17,18). The parallel dissociation pattern indicates that the overall stability of the complex is governed by the robust intrinsic affinity of the engineered polymerase for the DNA template. Regardless of the initial nucleotide binding rate, the polymerase effectively acts as a stable molecular anchor.

Importantly, this profound stability is not an artifact of non-specific surface fouling or irreversible protein denaturation. Upon the introduction of a high-salt stripping buffer, the optical signal rapidly and completely returned to the initial baseline, confirming full probe regeneration (Fig. S6). Collectively, the BLI data demonstrate how the engineered polymerase acts as a stable molecular anchor, dynamically engaging incoming dNTPs. This strong intrinsic affinity establishes the fundamental kinetic foundation for our SMB strategy. However, the mass-dependent optical readout of BLI primarily reflects the macromolecular binding status of the enzyme, lacking the sensitivity to directly visualize the prolonged retention of the small dNTP molecule within the active site. To unambiguously confirm the stability of the fully assembled ternary complex, we next evaluated the fluorescence signal retention directly on a sequencing platform.

### 3.3 On-Chip Evaluation of Ternary Complex Stability and Base Recognition

A functional SMB cycle relies on three flowcell-level prerequisites: reversible nucleotide binding, prolonged fluorescence stability, and highly accurate base identification. To evaluate these properties under actual sequencing conditions, the system was implemented on a commercial flowcell platform (Saluseq Nimbo). Following standard cluster generation and template linearization on the flowcell surface (outlined in Section 3.1), the basic SMB interrogation cycle was initiated by introducing the engineered polymerase and fluorescent dNTPs mixture.

Following ternary complex assembly and clearance of unbound nucleotides, dense and intensely fluorescent clusters were clearly resolved (Fig. 3A). The captured images displayed four distinct pseudocolors corresponding to the four fluorescently labeled α,β-m-dNTPs. The remarkable color purity of individual clusters qualitatively highlights the high signal-to-noise ratio and the stringent nucleotide-binding specificity of the system. To reset the flowcell, a high-salt stripping buffer was applied, which immediately abolished the cluster signals and restored a uniformly dark background (Fig. 3A). Unlike conventional SBS chemistries, which necessitate the chemical cleavage of covalently linked fluorophores, this rapid signal elimination is achieved solely through the physical dissociation of the polymerase anchor. Crucially, the total absence of residual fluorescence following this high-salt wash confirms that no enzymatic extension took place during the imaging window; if unwanted incorporation had occurred, the fluorophores would have remained covalently attached to the DNA strands. This distinct on/off visual toggling clearly demonstrates that our SMB system captures the target nucleotide strictly via reversible, non-covalent binding, completely preventing premature covalent incorporation and residual “chemical scars”.

**Figure 3.**
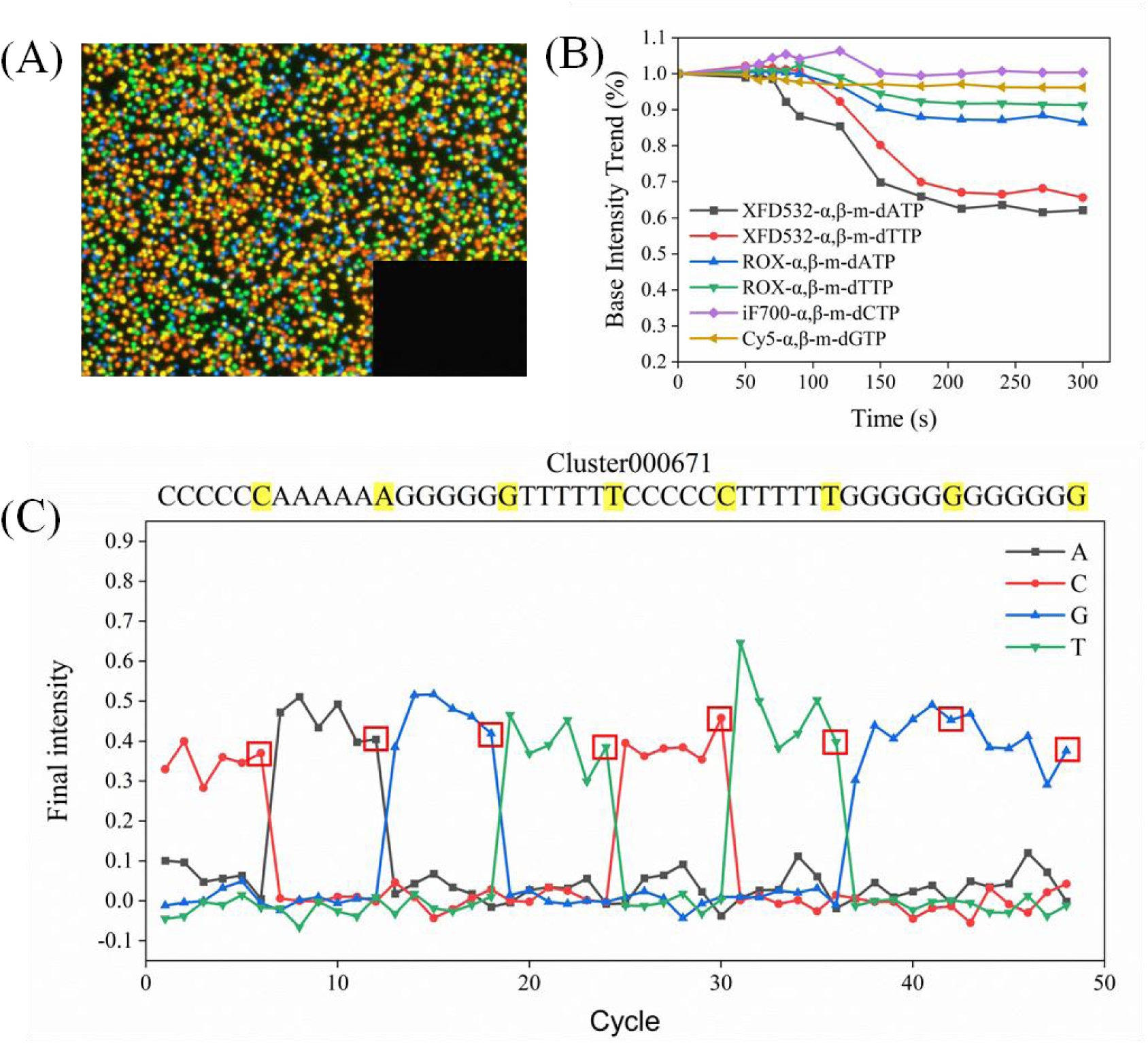
Dissociation and Accurate Base Recognition of Ternary Complexes on a Sequencing Chip. (A) Representative fluorescence images of DNA clusters on the flowcell. Images were acquired during sequencing on the Saluseq Nimbo. The bottom-right panel shows the flowcell after stripping, demonstrating that cluster signals were effectively removed. (B) On-chip evaluation of ternary complex stability. Fluorescence signal retention of ternary complexes measured on the sequencer. Base intensity trends were normalized to the initial fluorescence intensity at 0 s (defined as 100%) and monitored for 300 s for six fluorescently labeled α,β-m-dNTPs. (C) On-chip evaluation of ternary complex base recognition consistency. Fluorescence signals from SMB and SBS on the sequencer, at each base position, the SMB signal was acquired five times, followed by a single SBS signal acquisition. SBS signals are highlighted with red boxes.

Building on this reversible binding mechanism, we quantitatively tracked the fluorescence signal retention to determine the temporal stability of the ternary complex. The temporal profiles revealed remarkable structural robustness for iF700-α,β-m-dCTP, ROX-α,β-m-dTTP, and Cy5-α,β-m-dGTP (Fig. 3B). iF700-α,β-m-dCTP exhibited the highest stability, maintaining its initial fluorescence intensity essentially unchanged up to 300 seconds. Similarly, the signals for ROX-α,β-m-dTTP and Cy5-α,β-m-dGTP remained highly stable, retaining >80% and >90% of their initial intensities, respectively, over the same 300-second incubation period. In contrast, the fluorescence of XFD532-α,β-m-dATP remained stable for approximately 100 seconds before decaying to roughly 30% of its initial value at the 140-second mark. To determine whether this decline was caused by complex dissociation or fluorophore characteristics, we performed a fluorophore-swapping control experiment (exchanging XFD532 and ROX between A and T). The results confirmed that the rapid signal drop for base A was an artifact of fluorophore-specific quenching (associated with XFD532), rather than a global structural collapse of the ternary complex. Given that standard flowcell imaging requires only sub-second exposure times per field of view, this >100-second stability window provides an ample temporal margin for robust signal acquisition.

Next, SMB base identification fidelity was directly evaluated using a 48-cycle hybrid assay performed on flowcell clustered with a random DNA library (Fig. 3C). The assay was divided into 8 blocks, each interrogating a single nucleotide position on the template through a “5 SMB + 1 SBS” design. Within each block, the flowcell underwent 5 consecutive SMB cycles—comprising binding, imaging, and stripping without catalytic metal ions—followed by a standard SBS cycle to covalently incorporate the nucleotide, image the corresponding base, and advance the strand. Tracking individual clusters throughout this hybrid assay revealed highly reproducible binding behavior. Based on the algorithm-processed final intensities (Fig. 3C, y-axis), a randomly selected representative cluster (Cluster 000671) yielded 100% concordant base calls across the 5 repeated SMB interrogations. These uniform readouts were accompanied by consistently high signal-to-noise ratios, re-confirming the absence of background incorporation during the binding phase. Crucially, the base identified during the 6th catalytic SBS step matched the consensus call of the preceding 5 SMB cycles across all 8 sequential template positions. This strict concordance validates that our novel SMB system accurately and repeatedly recognizes the correct complementary nucleotide. Together, these flowcell data establish a reliable biochemical foundation for the continuous, full-read SMB sequencing workflow.

### 3.4 General Sequencing Performance on the *E. coli* Genome

The sequencing performance of the SMB chemistry was evaluated using an *E. coli* standard library in a paired-end 150 bp (PE150) run on the Saluseq Nimbo platform. The system generated sequence outputs with a balanced base composition, where the distribution for A, T, G, and C remained at approximately 25% throughout the 150 cycles of each read, precisely matching the expected ∼50% GC content of the *E. coli* reference genome (Fig. 4A). Whereas the fraction of bases at ≥Q30 declined markedly for SBS, especially over the final 50 cycles (cycles 101–150), SMB maintained a consistently high Q30 fraction throughout the 150-cycle read (Fig. 4B). Averaged across all cycles, SMB yielded a Q30 of 98.64% versus 95.85% for SBS, a gain of 2.79 percentage points. At the more stringent Q40 threshold, SMB still retained 95.95% of bases—only 2.69 percentage points below its own Q30 value (Table S2), indicating that the quality distribution remained tightly clustered at the high end. The corresponding SBS value could not be assessed because the SBS pipeline reports binned quality scores that do not resolve Q40.

**Figure 4.**
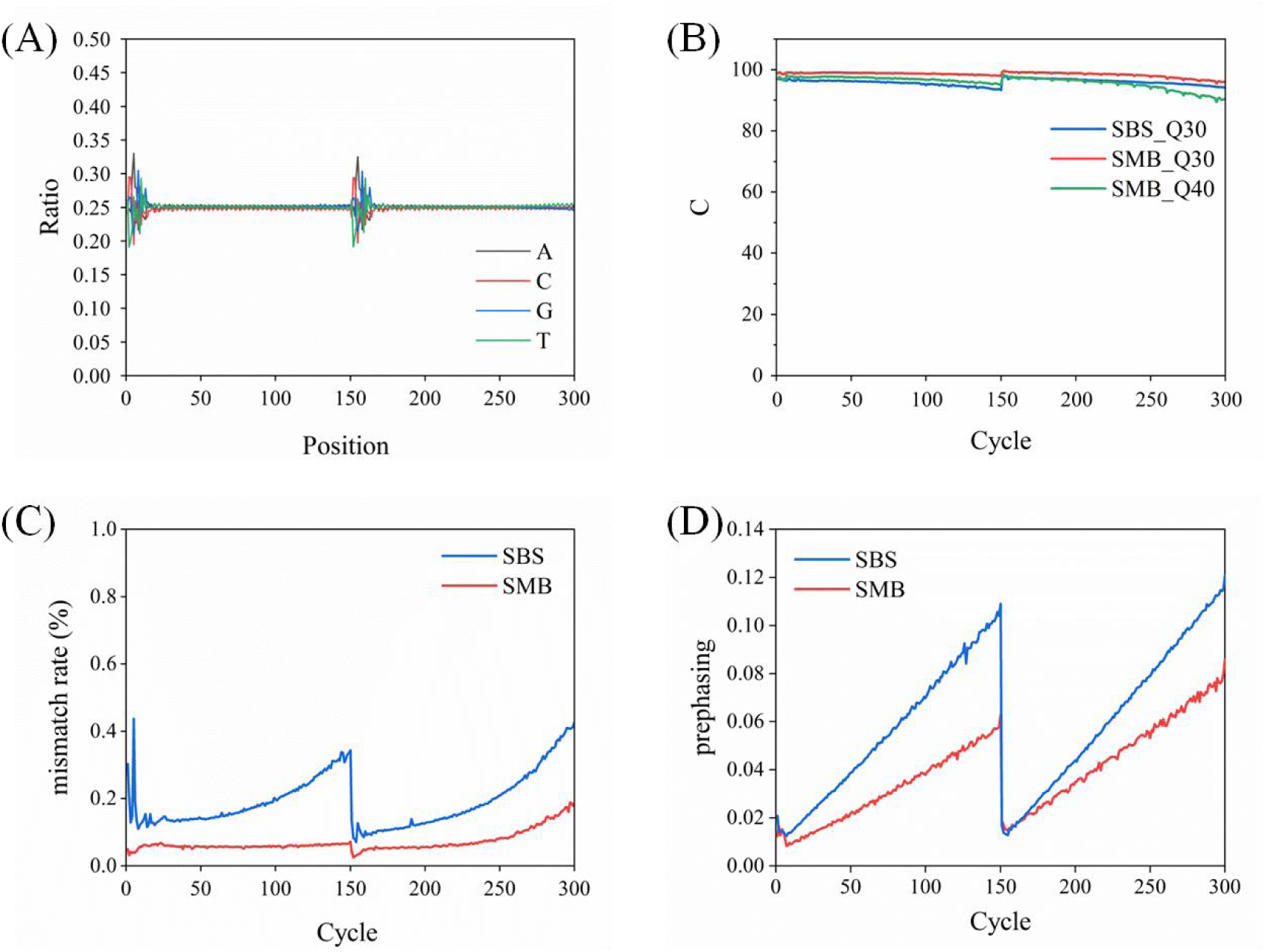
Performance of the SMB and standard SBS in a 2 × 150 bp *E. coli* sequencing run. (A) ATCG ratio. (B) Per-cycle Q30 percentage and Q40 percentage, defined as the percentages of bases with a quality score ≥30 and ≥40, respectively, at each cycle. (C) Per-cycle mismatch rate (%). (D) Prephasing.

The per-cycle mismatch rate for SMB started at a low initial level of approximately 0.05% and accumulated at a significantly suppressed rate compared to the SBS control as the run progressed through the 150th cycle (Fig. 4C). This sustained accuracy is primarily driven by the system’s suppressed prephasing kinetics. Phasing analysis revealed that the SMB platform maintained an ultra-low prephasing trajectory from start to finish (Fig. 4D). Specifically, the prephasing slope for SMB was calculated at 0.04%/cycle, and the cumulative prephasing at the 150th cycle reached only 0.07, representing a 1.5-fold reduction compared to SBS. Notably, although non-extendable α,β-m-dNTPs are employed during the interrogation phase, the prephasing baseline remains non-zero due to the mandatory use of 3′-azidomethyl-blocked cold dNTPs for catalytic extension. Nevertheless, the SMB system successfully restricts overall prephasing accumulation, thereby securing the sustained high sequencing quality across the entire read.

To evaluate the robustness of the SMB chemistry at extended read lengths, we performed a 300 bp single-end (SE300) run on the *E. coli* library. The run yielded high-quality data, with a mapping rate of 99.99%, 97.07% of bases at ≥Q30 and a mean mismatch rate of 0.25% (Table S3). The Q30 fraction remained high over the first 150 cycles and declined gradually thereafter (Fig. 5A); in parallel, the per-cycle mismatch rate started at ≈ 0.1% and rose toward the end of the read, reaching 1.2% at the final cycle (Fig. 5B). As an external benchmark, we compared these data with published Element AVITI (avidity-based sequencing) data generated at the same 300-cycle read length (17). SMB gave a higher fraction of bases at ≥Q30, both on average across the read (97.07% versus 96%) and at the final cycle (88.52% versus 85%). Because both datasets span 300 cycles, we compared the terminal 50 cycles (cycles 251–300) directly: the mismatch rate increased more gradually for SMB than for the AVITI dataset, reaching 1.2% at cycle 300 compared with ≈1.95% for AVITI. These data indicate that the fidelity advantage of SMB persists through the final cycles of a 300-cycle read, with a slower accumulation of cycle-dependent mismatches.

**Figure 5.**
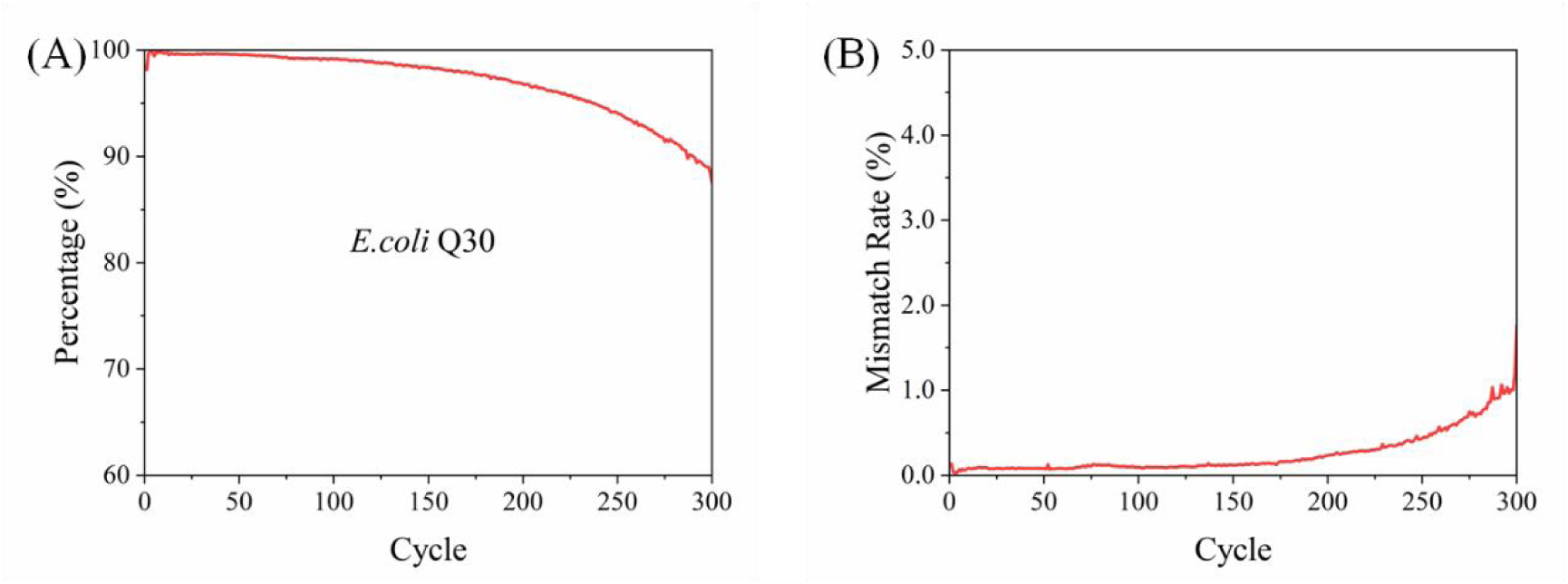
Performance of a 300-cycle *E. coli* sequencing run. (A) Per-cycle Q30 percentage. Overall Q30 percentage exceeds 97.07% and end of read has 87.05% Q30. (B) Per-cycle mismatch rates (%).

### 3.5 Performance in Whole-Genome Variant Calling

We compared the performance of SMB and SBS chemistries in whole-genome sequencing. To minimize the contribution of library preparation, a single HG001 library was sequenced on the Salus PRO platform using both SMB and SBS chemistries and on an Illumina NovaSeq platform using SBS chemistry. The three datasets were processed with a single analysis pipeline, so any residual differences can be attributed primarily to sequencing chemistry rather than library construction. Mapping rates were >99.9% for both SMB and Salus SBS and 99.59% for NovaSeq SBS. Among the three datasets, SMB yielded the highest proportion of bases at ≥Q30 and the highest proportion of the genome covered at ≥ 20 × (Table S4), suggesting that the SMB not only sustains but improves primary data quality relative to SBS chemistry. We then assessed variant-calling concordance against the benchmark truth set. To control for coverage- and pipeline-related effects, all three datasets were subsampled to a uniform depth of 35× and processed through an identical alignment and variant-calling pipeline. SMB achieved the highest F scores for both variant classes—99.61% for SNPs and 99.05% for InDels—compared with 99.33% and 98.69% for NovaSeq SBS and 99.53% and 98.80% for Salus SBS (Fig. 6). This advantage was consistent across all six metrics: SMB also showed the highest SNP and InDel recall (99.30% and 98.42%) and precision (99.91% and 99.69%), indicating concurrent gains in sensitivity and precision rather than a trade-off between them.

**Figure 6.**
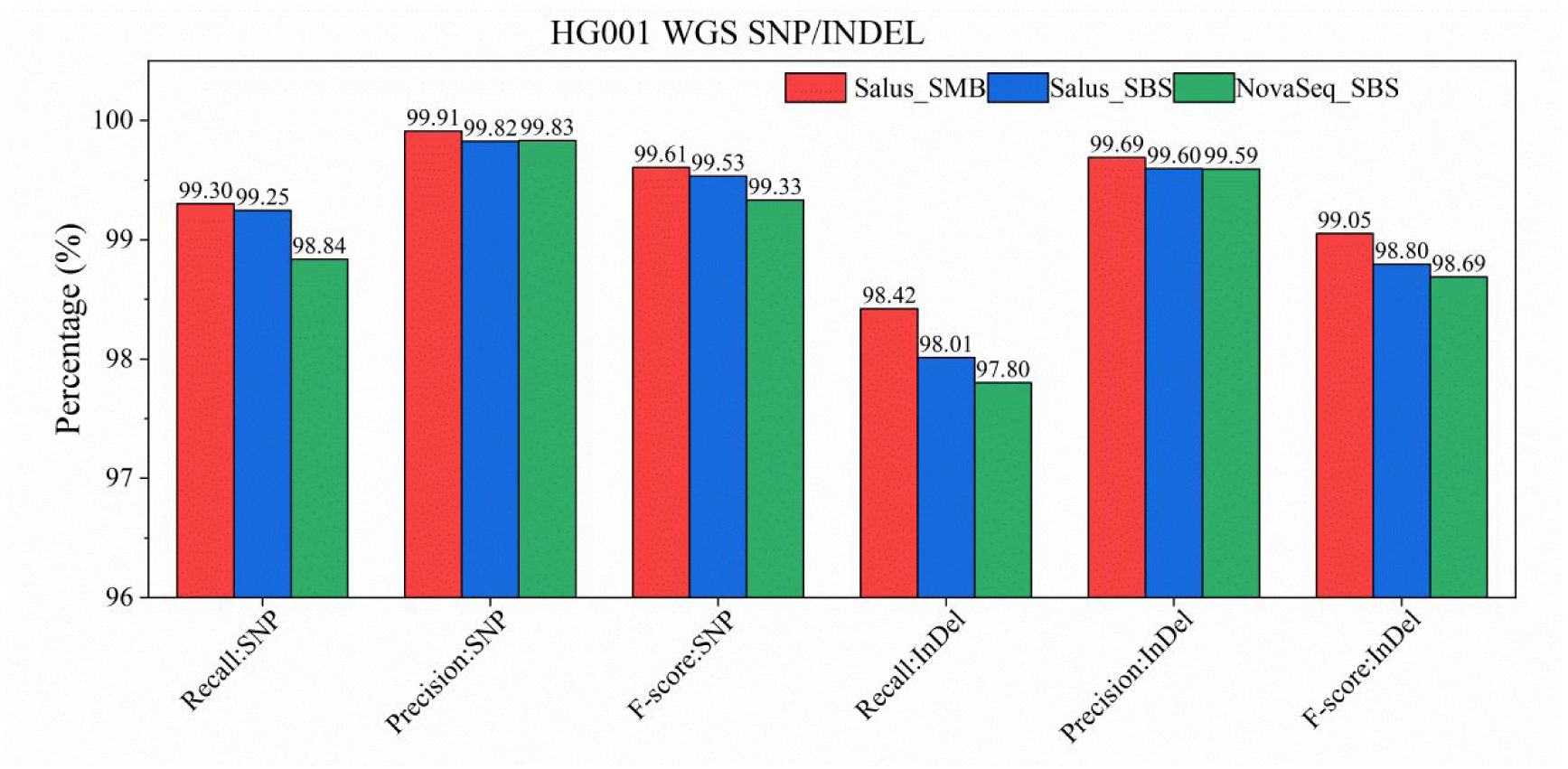
Variant-calling accuracy of SMB and SBS chemistries in whole-genome sequencing. Recall, precision and F-score for SNP and InDel calling in a single HG001 library sequenced on the Salus PRO platform with SMB and SBS chemistries and on an Illumina NovaSeq platform with SBS chemistry.

## 4. Conclusion

In this study, we established that a simplified monovalent binding framework can achieve the high-fidelity sequencing performance typically reserved for more complex multivalent architectures. The foundational achievement of our work lies in the biophysical validation that a rationally engineered DNA polymerase acts as a stable molecular anchor, enabling the formation of a “kinetic trap”. As revealed by bio-layer interferometry, this high intrinsic affinity for the DNA template allows for a stable ternary complex residence time of 100-300 seconds, effectively overcoming the inherent kinetic instability of single-nucleotide binding. By synergizing this engineered enzyme with non-extendable α,β-m-dNTPs in a non-catalytic environment, we have demonstrated that monovalent binding is a robust and viable paradigm for high-precision optical interrogation. This biophysical stability directly translates into a “scarless” sequencing chemistry that effectively circumvents the cumulative constraints of traditional SBS. By decoupling base interrogation from strand extension, the SMB system preserves a native-like DNA backbone, which we have proven to be the key to mitigating prephasing errors and sustaining signal integrity through extended read lengths of up to 300 cycles. Additionally, the simplified organic substrates and reduced reagent consumption of the SMB chemistry make it highly favorable for the large-scale manufacturing of sequencing reagents. Collectively, the kinetically stabilized SMB paradigm provides a powerful, cost-effective, and high-accuracy framework that simplifies the biochemical landscape of next-generation sequencing.

## ASSOCIATED CONTENT

## Supporting Information

The Supporting Information is available free of charge at https://www.biorxiv.org/

### Supporting Tables and Figure

Synthesis of Fluorescently Labeled α,β-m-dNTPs

Figure S1. Synthesis route for fluorescently labeled α,β-m-dNTPs

Figure S2. HPLC of ROX-α,β-m-dTTP

Figure S3. HPLC of XFD532-α,β-m-dATP

Figure S4. HPLC of Cy5-α,β-m-dGTP

Figure S5. HPLC of iF700-α,β-m-Dctp

### Biochemical Experiments

Table S1 The dissociation rate of the binary and ternary complex

Table S2 Reads quality and mapping results of E. coli genomic DNA library (PE150)

Table S3 Reads quality and mapping results of E. coli genomic DNA library (SE300)

Table S4 Reads quality and mapping results of WGS analysis with human genome sample (HG001) Figure S6 BLI sensorgram of 9°N DNA polymerase over a full assay cycle

### Data availability

The sequencing raw data have been deposited in the Sequence Read Archive at NCBI (http://www.ncbi.nlm.nih.gov/sra) under the BioProject accession number PRJNA1517771.

## AUTHOR INFORMATION

### Author Contributions

Conceptualization, E.L.; methodology, H.W., S.Y., J.X. and S.X.; software, K.J., W.C.; validation, S.Y., D.Y., S.Y and D.C.; formal analysis, P. W., H.X.; Preparation of enzymes and sequencing libraries, G.L., Q.C., C.Z.; writing—original draft preparation, S.Y., H.W., J.X., S.X.; writing—review and editing, H.W., S.X. and E.L.; project administration, E.L.; funding acquisition, E.L., G.W., and L.Z.

All authors have read and agreed to the published version of the manuscript.

### Funding

This work was supported by internal research funds from Shenzhen Salus BioMed Co., Ltd.; and by the Guangxi Key Research and Development Program [grant number FN2600640608].

### Conflict of Interest

All authors are employees of Shenzhen Salus BioMed Inc. Ltd. Two patents (CN122012683A and CN122036828A) related to this work have been filed by Salus Biomed.

## ACKNOWLEDGEMENT

The authors thank other colleagues of Salus Biomed for technical assistance with library preparation, sequencing and data analysis.

Thanks for Figdraw.

