## Supplemental File for "A Simplified Sequencing-by-Monovalent-Binding System Enabled by Kinetically Stabilized, Non-Extendable Nucleotides"

* Correspondence: liuek@salus-bio.com; .

### Synthesis of Fluorescently Labeled α, β-m-dNTPs


Figure S1. Synthesis route for fluorescently labeled α,β-m-dNTPs

Figure S2. HPLC of ROX-α,β-m-dTTP

Figure S3. HPLC of XFD532-α,β-m-dATP

Figure S4. HPLC of Cy5-α,β-m-dGTP

Figure S5. HPLC of iF700-α,β-m-dCTP


### Supporting Tables and Figure


Table S1 The dissociation rate of the binary and ternary complex

Table S2 Reads quality and mapping results of *E. coli* genomic DNA library (PE150)

Table S3 Reads quality and mapping results of *E. coli* genomic DNA library (SE300)

Table S4 Reads quality and mapping results of WGS analysis with human genome sample (HG001)

Figure S6 BLI sensorgram of 9°N DNA polymerase over a full assay cycle

### Synthesis of Fluorescently Labeled α,β-m-dNTPs

All commercially available reagents and solvents, ROX (AAT Bioquest, cat. no. 382), XFD532 acid (AAT Bioquest, cat. no. 1795), Cy5 acid (Okeanos, cat. no. OK-F-13103), iFluor® 700 acid (AAT Bioquest, cat. no. 71701) were of analytical grade and employed without further purification unless otherwise specified. Reactions were monitored using high-performance liquid chromatography (Thermo Ultimate 3000). Reversed-phase column chromatography was carried out with C18 silica gel (Gemini® 5 μm NX-C18 110 Å). Mass spectra were acquired using an electrospray ionization mass spectrometer (Thermo ISQ EM).

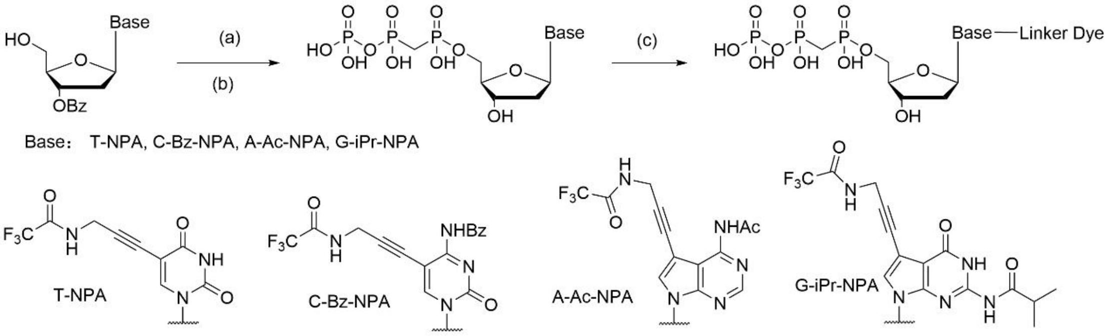


**Figure S1. Synthesis route for fluorescently labeled α,β-m-dNTPs.** Reaction conditions: (a) $PO(OMe)_3$ , proton sponge, bis(dichlorophosphoryl) methane, 4 h, 49%; (b) MeCN, TEA, tetrazole, bis(2-cyanoethyl) diisopropy lamidophosphite, 4 h, 1.0 M TBHP in toluene, 3 h followed by $NH_4OH$, 34%; (c) DMF, TSTU, DIPEA, 2 h followed by dye-linker (iF 700 linker, Cy5 linker, Rox linker, XFD 532 linker)

The synthetic routes for the four bases are analogous. ROX-α,β-m-dTTP is used here as a representative example:

(a) To a dry 50 mL round-bottomed flask was added T-NPA (2.04 g, 4.24 mmol), followed by trimethyl phosphate (30 mL) to achieve complete dissolution. The solution was cooled to 0 °C in an ice bath, and 1,8-bis(dimethylamino)naphthalene (1.81 g, 8.48 mmol) was added as an acid scavenger. After stirring for 5 min, bis(dichlorophosphoryl)methane (1.28 g, 5.08 mmol) was added portionwise. The reaction mixture was kept at 0 °C for 1 h and then warmed to room temperature with continuous stirring for another 3 h. Upon reaction completion, the reaction was quenched with ice-cold water. The crude product was purified via reverse-phase chromatography (eluent: water/methanol = 5:1) to afford α,β-m-dTDP-NPA (1.26 g) as a white solid in 49% yield. ESI-MS: m/z = 640.0 $[M+H]^+$.

(b) A dry Schlenk tube was charged with α,β-m-dTDP-NPA (1.26 g, 1.97 mmol) and anhydrous acetonitrile (15 mL). Triethylamine (0.60 g, 5.92 mmol) and 1H-tetrazole (0.28 g, 3.98 mmol) were added sequentially, and the mixture was stirred until full dissolution. Bis (2-cyanoethyl) diisopropylamidophosphite (0.749 g, 2.37 mmol) was then added slowly, and the reaction mixture was stirred at room temperature for 4 h. The resulting mixture was cooled to 0 °C, and a 1.0 M tert-butyl hydroperoxide solution in toluene (3.95 mL) was added dropwise. The mixture was stirred at 0 °C for 1 h and then warmed to room temperature for an additional 2 h. Concentrated aqueous ammonia ($NH_4OH$, 5 mL) was subsequently added, and the mixture was stirred at room temperature for 3 h to remove the 2-cyanoethyl protecting groups. The solvent was removed under reduced pressure, and the residue was purified by reverse-phase column chromatography (eluent: water/acetonitrile = 1:1, containing 0.1% TEAB) to afford the target product α,β-m-dTTP (0.366 g) in 34% yield. ESI-MS: m/z = 520.0 $[M+H]^+$.

(c) To a dry 2 mL reaction vial were added ROX-Linker (27.1 mg, 0.0246 mmol) and O-(N-succinimidyl)-N,N,N′,N′-tetramethyluronium tetrafluoroborate (TSTU, 13.1 mg, 0.0513 mmol). Anhydrous N,N-dimethylformamide (DMF, 0.2 mL) was injected, and the mixture was stirred at room temperature under a nitrogen atmosphere for 5 min until complete dissolution. N,N-Diisopropylethylamine (DIPEA, 10.2 μL, 0.0615 mmol) was then added, and stirring was continued for 30 min to activate the carboxylic acid. α,β-m-dTTP (10.6 mg, 0.0205 mmol) was subsequently introduced, and the reaction mixture was stirred at room temperature under nitrogen for 6 h (progress monitored by HPLC). Upon completion, the reaction was quenched by the addition of water (1.0 mL). The mixture was filtered and purified by reverse-phase C18 preparative chromatography (eluent: water/acetonitrile = 1:1, containing 0.1% TEAB) to afford the ROX-α,β-m-dTTP (28.0 mg).

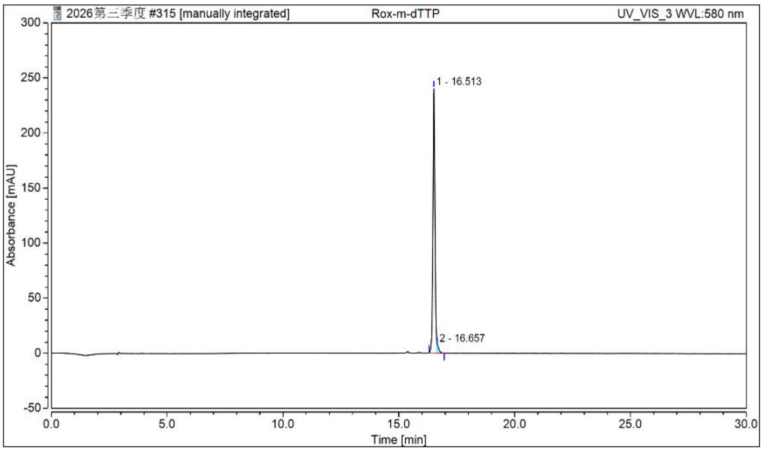


**Figure S2. HPLC of ROX-α,β-m-dTTP**

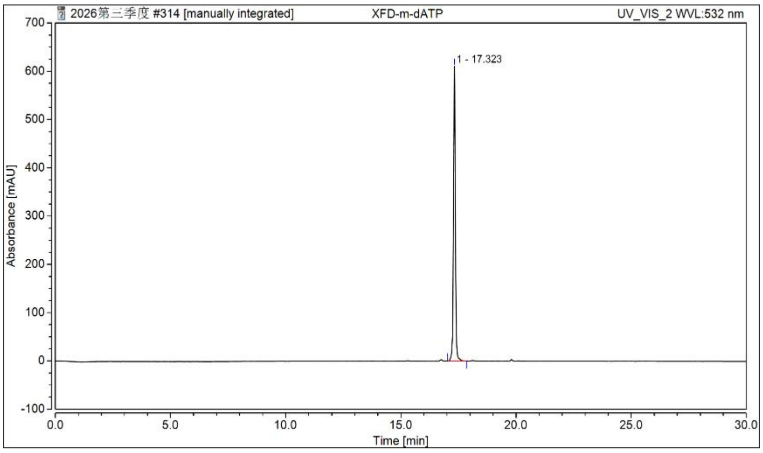


**Figure S3. HPLC of XFD532-α,β-m-dATP**

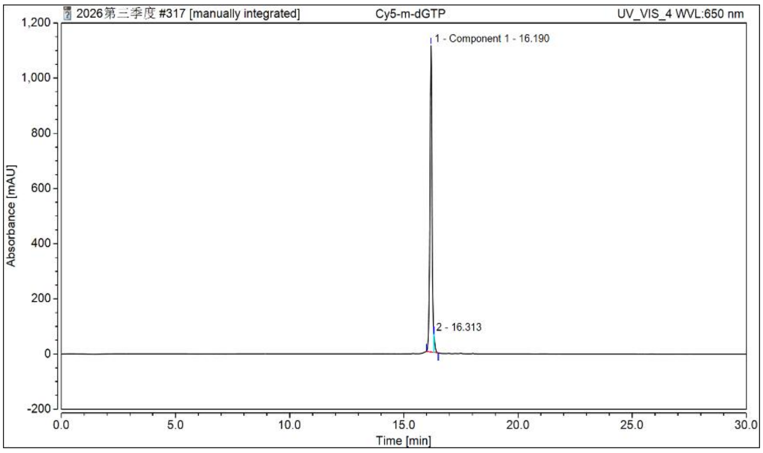


**Figure S4. HPLC of Cy5-α,β-m-dGTP**

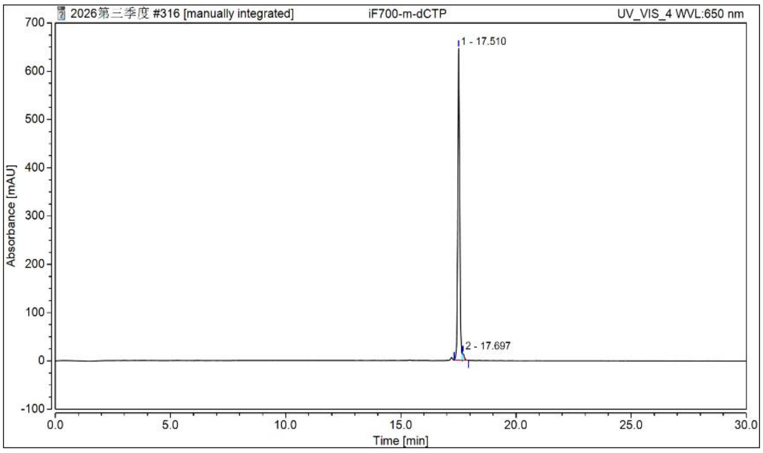


**Figure S5. HPLC of iF700-α,β-m-dCTP**

**Table S1. The dissociation rate of the binary and ternary complex**

| Metric | $K_{off}$ (1/s) | $K_{off}$ Error | Dissoc $R^2$ |
| --- | --- | --- | --- |
| 9°N DNA polymerase | 2.723E-03 | 2.028E-04 | 0.025862 |
| 9°N DNA polymerase with XFD532-α,β-m-dATP | 1.648E-03 | 2.696E-04 | 0.026451 |
| 9°N DNA polymerase with ROX-α,β-m-dTTP | 2.552E-03 | 1.899E-04 | 0.02554 |
| 9°N DNA polymerase with iF700-α,β-m-dCTP | 2.414E-03 | 2.232E-04 | 0.024276 |
| 9°N DNA polymerase with Cy5-α,β-m-dGTP | 2.390E-03 | 4.840E-04 | 0.024516 |

**Table S2. Reads quality and mapping results of *E. coli* genomic DNA library (PE150)**

| Metric | Salus SBS | SMB |
| --- | --- | --- |
| Raw total_reads(M) | 80.00 | 81.78 |
| Raw_Q30 (%) | 95.85 | 98.64 |
| Raw_Q40 (%) | - | 95.95 |
| Clean_Q30 (%) | 96.11 | 98.65 |
| Clean_GC_content (%) | 50.66 | 50.06 |
| Duplication_rate (%) | 3.70 | 4.26 |
| Mapping_rate (%) | 99.99 | 99.99 |
| MAPQ = 60_reads_rate (%) | 97.53 | 97.59 |
| Mismatch_rate (%) | 0.25 | 0.07 |

**Table S3. Reads quality and mapping results of *E. coli* genomic DNA library (SE300)**

| Metric | SMB sequence |
| --- | --- |
| Raw total_reads(M) | 57.09 |
| Raw_Q30 (%) | 97.07 |
| Clean_Q30 (%) | 98.17 |
| Clean_GC_content (%) | 51.03 |
| Mapping_rate (%) | 99.99 |
| MAPQ = 60_reads_rate (%) | 97.44 |
| Mismatch_rate (%) | 0.25 |

**Table S4. Reads quality and mapping results of WGS analysis with human genome sample (HG001)**

| Metric | SMB | NovaSeq SBS | Salus SBS |
| --- | --- | --- | --- |
| Raw_Q30(%) | 94.43 | 92.35 | 92.12 |
| Raw_Q40(%) | 91.55 | - | - |
| Clean_Q30(%) | 94.81 | 94.22 | 92.51 |
| Clean_Q40(%) | 92.03 | - | - |
| Duplication_rate(%) | 6.83 | 39.23 | 5.17 |
| Mean_coverage_depth | 35.2 | 35.5 | 35.3 |
| Mapping_rate(%) | 99.94 | 99.59 | 99.95 |
| Coverage_at_least_20×(%) | 94.67 | 94.55 | 93.67 |
| Coverage_at_least_30×(%) | 72.47 | 70.82 | 70.37 |

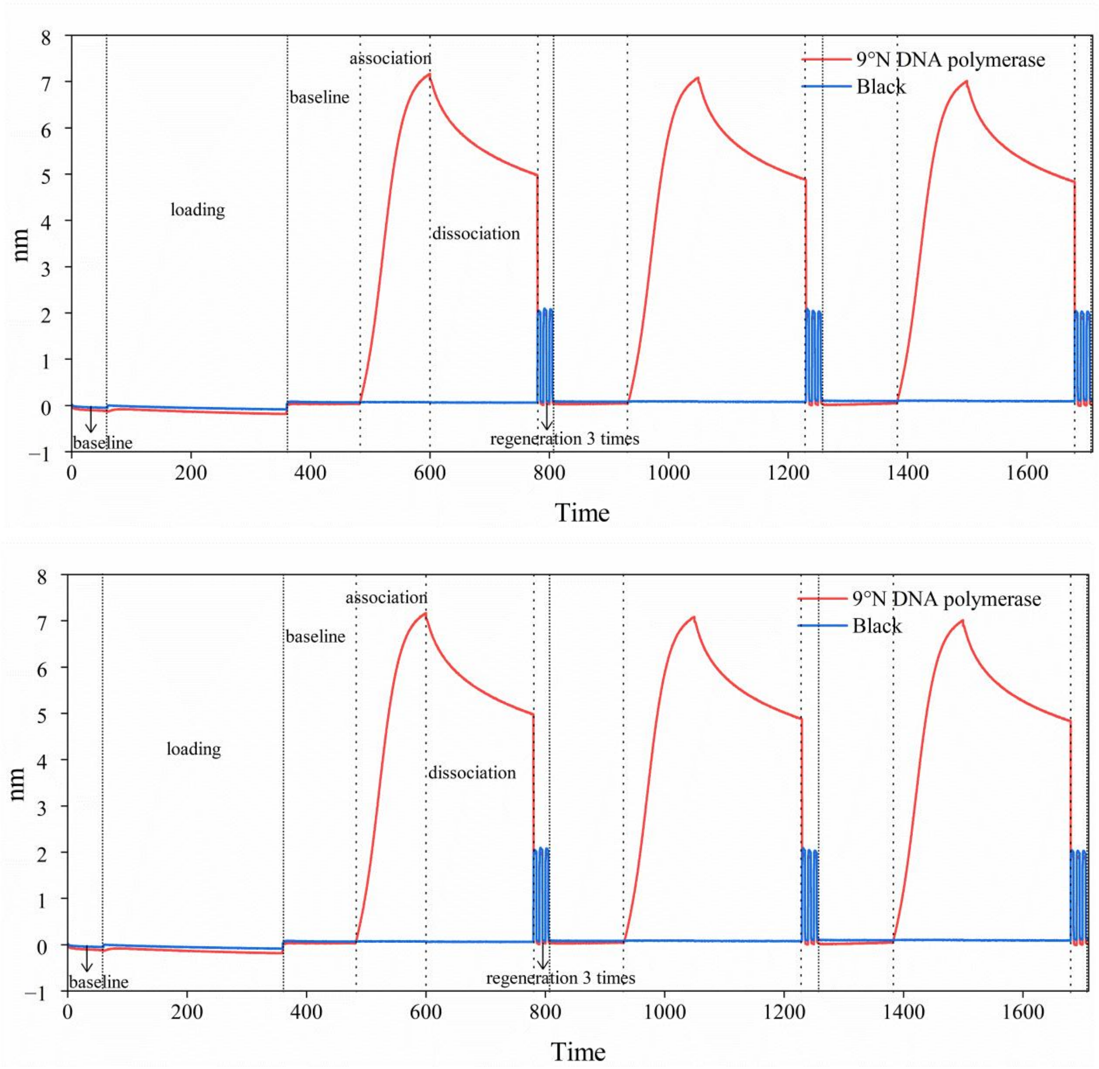


**Figure S6. BLI sensorgram of 9°N DNA polymerase over a full assay cycle**. Typical BLI response curves (nm) for the 9°N DNA polymerase and blank control, each comprising loading, baseline, association, dissociation, and regeneration phases.
